# Evidence of early senescence in Quebec native plants treated with high doses of lithium

**DOI:** 10.64898/2026.12.11.772714

**Authors:** Arielle Limoges, Juan Pablo Jaramillo-Correa, Matthieu Moingt, Maikel Rosabal, Hugo Roy-Sincennes, Frederic E. Pitre

**Affiliations:** Institut de recherche en biologie végétale, Département de Sciences Biologiques, Université de Montréal and Jardin botanique de Montréal, Montréal, QC, Canada; Department of Evolutionary Ecology, Institute of Ecology, Universidad Nacional Autónoma de México, Ciudad Universitaria, 04510, Mexico City, Mexico; Laboratoire d’Analyses Environnementales, Institut des Sciences de l’Environnement (LAE-ISE), Université du Québec à Montréal, Faculté des sciences, Pavillon Président Kennedy, 201, avenue Président-Kennedy, Montréal (Québec) H2X 3Y7, Canada; Université du Québec à Montréal, Département des sciences biologiques, Succursale Centre-ville, Montréal (Québec) H3C 3P8, Canada

**Author notes:** Corresponding author: Arielle Limoges. Department of Geography, Planning and Environment, Concordia University, 1455 de Maisonneuve Blvd. West, Montreal, QC H3G 1M8, Canada.

**Keywords:** Lithium, Toxicity, Photosynthesis, Phylogeny

## Abstract

Lithium (Li) exploitation has increased substantially with the emergence of technologies requiring Li-based batteries. However, the impact of soil contamination on terrestrial plants after mining activities remains uncertain. Recent studies have mostly focused on species relevant to the food industry, while little is known for native and wild plants. This study aims to expand knowledge of the impact of Li contamination in soil on plant communities surrounding mining sites. We selected 21 plant species with a broad phylogenetic representation and a wide distribution across Quebec (Canada). Plants were exposed to Li concentrations of 200 mg/L (1 g Li total) in a controlled mesocosm experiment. We observed both positive and negative responses to the treatment but did not find a clear phylogenetic signal in these patterns. Li-exposed plants, notably *Acer saccharum*, *Betula alleghaniensis*, and *Populus tremuloides*, showed early leaf senescence and strong signs of ageing, such as yellowing and drying, on older leaves in September. All deciduous trees in the Li-contaminated substrate showed early senescence in mid-October, accompanied by a decrease in photosynthesis. Our results indicate that Li exposure strongly affects multiple native plant species, highlighting the potential environmental risks associated with the mining and extraction of this critical metal.

## Introduction

The energy transition underway for the past few decades aims to transition from fossil fuels to electricity as the primary energy source (IRENA, 2023). To achieve this, wind and solar farms are being built alongside existing electricity sources. This creates a growing need to produce lithium-ion batteries. These batteries are essential for storing large amounts of energy, and for manufacturing electric cars, mobile phones, and other rechargeable devices (Bibienne et al., 2020). Consequently, the growing demand for lithium (Li), considered a critical mineral because of its strategic importance for the energy transition and battery technologies, has stimulated the development of new mining operations and increased global production (Mohr *et al*., 2012). These mines release dissolved contaminants into the environment, but the extent of their harmful effects is still poorly understood.

Lithium (Li), discovered in 1817, is an alkali metal found in the environment as mineral compounds such as spodumene, petalite, lepidolite, and amblygonite (Royal Society of Chemistry, no date). It is generally present in low concentrations in the environment, ranging from 2 mg/kg to 30 mg/kg (Shahzad *et al*., 2016). In small concentrations, lithium can promote plant growth and even compensate for K^+^ deficiencies (Kastori, Maksimovic, and Putnikdelić, 2022). However, at high concentrations, Li+ accumulation can reduce the availability of calcium (Ca^+2^), magnesium (Mg^+2^), and K^+^ in plants ([*Zea mays*] Franzaring *et al*., 2016). In addition, lithium acts directly on metabolic processes, reducing growth (Kastori, Maksimovic, and Putnikdelić, 2022). Kastori, Maksimovic, and Putnikdelić (2022) mentioned lithium’s interference with photosynthesis when present in the cytoplasm. Li^+^ also appears to act as a catalyst for the enzymatic activity of chlorophyllase, which degrades chlorophyll (Harpaz-Saad *et al*., 2007). Lithium accumulation causes noticeable deterioration of leaf lamina, with necrotic spots that reduce productive leaf surface area (Kastori, Maksimovic, and Putnikdelić, 2022). A decrease in photosynthetic activity has been observed in response to Li^+^ in *Zea mays* (Haweyla-Nowak et al., 2012), *Brassica carinata* (Li *et al*., 2009), and *Glycine max* (Shakoor *et al*., 2023a). Lithium’s inhibitory effect on water processes is also documented. Studies report a decrease in leaf turgidity (Shahzad *et al*., 2016) and in the proportion of active stomata (Kastori, Maksimovic, and Putnikdelić, 2022). Studies on lithium dose-response in plants are limited to species of agronomic interest, which often have a strong phylogenetic bias. The effects of lithium on wild and more phylogenetic diversified species remain to be investigated.

This study aims to: 1) determine the effects of lithium applications on 21 species from twelve families representative of the Quebec flora and 2) assess if phylogenetic relatedness informs on lithium tolerance. To achieve this, three measurements were used: growth, photosynthesis, and bioaccumulation.

## Materials and Methods

### 2.1 Substrate and Treatment Preparations

A substrate was prepared using a 1:1 ratio of gardening soil and wet sand. Black 6.52 L horticultural pots were filled three-quarters full of the substrate before planting. To achieve a final load of 1 g per plant, 250 mL of an aqueous LiCl solution at a concentration of 200 mg/L was prepared and added to the substrate 20 times for 8 weeks, from August 13, 2024, to October 8, 2024, with a minimum interval of 48 hours between applications. The 1 g Li^+^ per plant is the estimated amount of lithium present in the soil of mining facilities in Quebec.

### 2.2 Experimental Plan

Species from different vegetation layers and groups were selected (Table S1). For 20 of the 21 species, mature plants were purchased from the Aiglon Indigo nursery (Lourdes, QC, CA). *Trifolium repens* was sown directly into the substrate five weeks before the first treatment. All species underwent a three-week acclimatization period before the first treatment. The pots were divided into five blocks (five replicates per plant), with each block containing one control pot and one lithium pot for each one of the 21 species, for 42 pots per block. The experiment was conducted outdoors at the Institut de Recherche en Biologie Végétale (IRBV) at the Montreal Botanical Garden. Thus, the plants were exposed to similar environmental pressures as in the wild. The substrate was kept moist by regular watering to field capacity, in addition to the lithium applications.

### 2.3 Morphological and Ecophysiological Data Collection

Plant height was measured before the treatment began and then at two-week intervals until the end of the experiment (October 8, 2024). Plant height was measured in centimetres with a tape measure. The end of the tape was placed on the substrate surface, and the measurement was taken at the apex of the plant. The first period is the difference in size between measurements at week 0 and week 2, the second at week 0 and week 4, the third at week 0 and week 6, and the fourth at week 0 and week 8.

Stomatal conductance (gsw), which indicates gas exchange regulation by stomata, and the effective quantum efficiency of photosystem II (PhiPS2), which indicates photon use in energy production, were measured before treatment began and then weekly. These measurements were taken using the Li-600 portable device (*Li-Cor Environmental*), which functions as both a porometer and a fluorometer. Because this device requires a large leaf area, only 10 of the 21 species could be assessed. Measurements were taken on a single fully mature leaf per plant, randomly selected each week.

### 2.4 Sampling

Plants were harvested in their entirety one week after the final treatment. The aerial parts were collected first. Leaf, root, and soil samples were placed in 15 ml tubes and immediately frozen in liquid nitrogen. The remaining aerial parts were cut into pieces and stored in a paper bag. The remaining roots were stored in a plastic bag. Sample tubes and plastic bags were kept in the freezer at -20 °C.

### 2.5 Laboratory Data Collection

Each individual sample was weighed to determine wet weight. After drying in an oven at 70°C for 5 days, the aerial parts and roots were weighed again to determine dry weight. The tube samples were freeze-dried and then weighed to determine the dry weight.

To measure lithium accumulation, Li^+^ concentrations in digested leaf samples were determined using an Agilent 8900 ICP-QQQ. Leaf samples were ground into a fine powder using a mortar and pestle. For each sample, 50 mg of leaf tissue was digested with a mixture of 5 ml of Optima^TM^ grade nitric acid (HNO_3_; 68-70%), and 1 ml of Optima grade^TM^ hydrochloric acid (HCl; 35-38%) using a Multiwave GO Plus microwave digestion system (*Anton Paar*). The temperature was ramped from 20°C to 185°C over 10 minutes and then held at 185°C for 25 minutes.

Following digestion, samples were diluted 1:10 for control samples and 1:100 for treatment samples and adjusted to 2% HNO_3_ prior analysis. Li^+^ concentrations in digested leaf samples were determined using a triple quadrupole inductively coupled plasma mass spectrometer (ICP-QQQ; Agilent 8900, Santa Clara, CA) at the Laboratoire d’Analyses Environnementales (LAE) at UQAM. For quality control, analytical blanks (empty vials) were included and processed identically to the samples.

Mean metal concentrations in blanks were lower than the instrumental quantification Li^+^ limit (LOQ). One Certificated Reference Material (CRM) IPE-949 (*Solanum melongena l.*) for Li^+^ was subjected to the same digestion method. Acceptable recovery percentages ranged from 80 % to 96 % were reported.

### 2.6 Statistical Analyses

Student’s t-tests were performed for all variables, except lithium accumulation, to determine the difference between control and treated groups for each species. Assumptions were verified and tests adapted accordingly. The significance threshold was set at α = 0.10, as the number of replicates was limited and the plants were not in a controlled environment. The mean lithium accumulation for each species was calculated. Analyses of variance (ANOVA) were performed for all variables by family on the percentages of variation between control and treated groups. A principal component analysis (PCA) was conducted with all variables using the rda function (vegan). Null values were replaced with the mean value for each species/treatment.

We then developed a series of generalized linear mixed models to evaluate: (i) the effect of soil lithium treatment (fixed effects) on mean plant growth, mean plant biomass, and leaf lithium accumulation (each treated as an independent continuous response variable); (ii) the effect of leaf lithium accumulation (fixed effect) on mean plant growth and biomass (continuous response variables); and (iii) the combined effects of soil lithium treatment and leaf lithium accumulation (fixed effects) on mean plant growth and biomass (continuous response variables). All seven models included species identity as a random effect with varying intercepts to account for inherent differences among taxa and were fitted using restricted maximum likelihood in R with the lme4 package.

To account for the potential confounding effects of phylogenetic non-independence among species, we repeated the seven models above by incorporating a covariance matrix derived from a phylogenetic tree (i.e. phylogenetic generalized linear mixed models; PGLMM). Models assumed Gaussian error distributions and were fitted using restricted maximum likelihood in R with the phyr package. Phylogenetic relationships were obtained from the Open Tree of Life database (Hinchliff *et al*., 2015) using the approximate_match function for taxonomic queries. Because no fully resolved phylogeny with molecular-based branch lengths was available for all 21 species, branch lengths were estimated using Grafen’s method (Grafen, 1989). Model performance was compared using the Akaike Information Criterion (AIC).

Finally, we assessed the extent to which variation on mean plant growth, mean plant biomass, and mean lithium accumulation in leaves following soil lithium exposure reflected the phylogenetic relatedness of species. To do so, we estimated Blomberg’s K using a randomization test based on 9,999 simulations, and Pagel’s λ using a likelihood-based approach, both implemented with the phylosig() function in the phytools package in R.

## Results

### 3.1 Plant height

A reduction in plant height of lithium treated plants compared to controls was observed in 10 species out of 21 studied (Table S2) for a median decrease of 3.93 %. Considerable negative differences were noted in *Populus tremuloides*, *Sorghastrum nutans*, and *Trifolium repens,* and positive differences in *Alnus incana*, *Arctostaphylos uva-ursi*, *Cornus rugosa*, *Elymus canadensis*, *Picea glauca*, and *Picea mariana* (Fig. S1a). Plant height growth of *S. nutans* decreased by 4.25 cm (61.66% | p = .07, 95% CI [-0.37, 8.84]). Plant height growth of *P. tremuloides* and *T. repens* decreased by 8.71 cm (77.74% | p = .001) and 1.99 cm (70.05% | p < .001), respectively. The plant height growth of *A. incana*, *A. uva-ursi*, *C. rugosa* and *P. mariana* increased by 2.13 cm (306.83% | p < .001, 95% CI [-3.46, -0.78]), 1.45 cm (100.14% | p = .04, 95% CI [-2.86, -0.09]), 1.57 cm (100.95% | p = .09, 95% CI [-3.35, 0.29), and 4.83 cm (256.99% | p = .05, 95% CI [-9.81, -0.003]), respectively. The plant height growth of *E. canadensis* and *P. glauca* increased by 2.18 cm (177.11% | p = .07) and 1.15 cm (693.67% | p < .001), respectively. The greatest reduction in plant height growth was observed in *P. tremuloides* and the greatest increase *P. glauca*. We found no significant differences between species of the same family in their response to lithium treatment (Fig. S2).

### 3.2 Biomass

Biomass production differed depending on the species studied, fourteen species’ biomass decreased while ten species’ biomass increased when treated with high lithium doses (Table S2). Dry biomass yield was significantly lower in response to the lithium treatment for *Acer saccharum*, *Heliopsis helianthoides*, and *Populus tremuloides* (Fig. S1b). The biomass of *A. saccharum*, *H. helianthoides*, and *P. tremuloides* was reduced by 15.72 g (26.71% | p = .04, 95% CI [1.08, 30.35]), 20.20 g (32.19% | p = .07, 95% CI [-1.78, 42,19]), 22.26 g (28.41% | p = .09, 95% CI [-4.53, 49.05]), respectively. Oppositely, *A. uva-ursi* and *E. canadensis* had a significantly greater biomass with the lithium treatment (Fig. S1b). *A. uva-ursi* biomass increased by 8.76 g (70.92% | p = .05, 95% CI [-17.35, -0.16]) and *E. canadensis* biomass increased by 7.92 g (56.73% | p = .04, 95% CI [-15.52, -0.32]). The largest decrease in dry biomass was observed in *H. helianthoides* and the largest increase was observed in *A. uva-ursi*. We found significant differences among species within the same family in their response to lithium treatment (Fig. S3). Within Betulaceae, *B. alleghaniensis* showed a greater reduction in dry biomass than *A. incana*. Within Pinaceae, *P. strobus* showed a greater reduction in dry biomass than *P. glauca* and *Larix laricina*. The four other families with more than one species did not show any significant differences.

### 3.3 Photosynthesis

The photosynthetic capacity of the ten species studied was slightly inferior in lithium treated plants than controls (Table S2). We inferred photosynthetic capacity from two measurements: stomatal conductance (gsw) in mol m^-2^ s^-1^ and effective quantum efficiency of photosystem II (PhiPS2). The addition of lithium solute to the soil had a notable effect on gsw and PhiPS2 for *B. alleghaniensis* and *A. uva-ursi* (Fig. S4a). The gsw of *B. alleghaniensis* decreased by 0.131 mol m^-2^ s^-1^ (45.70% | p = .01). The PhiPS2 was reduced for *A. uva-ursi* and *B. alleghaniensis* by 0.111 (18.30% | p = .002, 95% CI [0.04, 0.18]) and 0.082 (16.21% | p = .03, 95% CI [0.01, 0.16]), respectively. We found significant differences among species within the same family in their response to lithium treatment (Fig. S5). For the Asteraceae, *H. helianthoides* showed a greater reduction than *S. canadensis* of both gsw and PhiPS2. For the Betulaceae, *B. alleghaniensis* showed a greater reduction than *A. incana* of only gsw.

All deciduous species showed precocious signs of senescence in the presence of lithium. *A. saccharum*, *B. alleghaniensis* (Fig. 1) and *P. tremuloides* displayed a clear distinction between control and treated plants as early as mid-September. Older leaves yellowed, with dry spots along the leaf blades and veins. By the end of the treatment, these three species had little to no leaves remaining on their branches. All other deciduous species in lithium contaminated soil exhibited advanced senescence by mid-October. Some species, particularly *A. uva-ursi* and *M. gale*, developed necrotic spots on their leaves in addition to yellow and red spots. Herbaceous species, especially those that flowered, like *H. helianthoides* and *S. canadensis,* became dry and brittle. Furthermore, *S. canadensis* treated individuals flowered earlier than control individuals. *L. laricina* showed fewer evident signs of early senescence, with yellowing only at the needle ends and dry older needles close to the trunk.

**Figure 1.** Early senescence of *Betula alleghaniensis*. (a) control plant on September 17, 2024. (b) treated plant on September 17, 2024. (c) control plant on October 10, 2024. (d) treated plant on October 10, 2024.

### 3.3 Lithium Accumulation

Lithium accumulation varied between species (Fig. S6). *Festuca rubra* had the highest lithium concentration in leaves at 806.46 μg/g and the highest estimated total lithium content at 85.81 mg. *Juniperus communis* had the lowest lithium concentration in leaves at 66.31 ug/g. *P. strobus* had the lowest estimated total lithium content at 1.51 mg.

Analyses of variance (ANOVA) for lithium concentration in leaves (Fig. S7) and estimated total lithium content (Fig. S8) revealed significant differences among species in the Betulaceae, Cupressaceae, Pinaceae and Poaceae families. Within Betulaceae, *A. incana* had a significantly greater lithium concentration in leaves and estimated total lithium content than *B. alleghaniensis*. Within Cupressaceae, *Thuja occidentalis* had a significantly higher lithium concentration in leaves than *J. communis*. Within Poaceae, *F. rubra* had a significantly greater lithium concentration in leaves and estimated total lithium content than *E. canadensis* and *S. nutans*. Within Pinaceae, *L. laricina* had a significantly higher lithium concentration in leaves than *P. glauca*, *P. mariana*, and *P. strobus*.

### 3.3 Phylogenetic effects

The principal component analysis revealed a positive relation between the variables studied and a homogenous distribution of species (Fig. 2). The first and second principal components explained 60.08% of the variation between species. The first principal component accounted for 40.15% of the variation, mainly driven by lithium accumulation and biomass. The second principal component accounted for 19.93% of the variation, mainly driven by stomatal conductance. All variables appear positively correlated. The species are distributed around the center of the plot, except for *F. rubra* in the bottom left corner, characterized by high lithium accumulation, and *B. alleghaniensis* and *P. tremuloides* in the bottom right corner, characterized by a decrease in all response variables. Species of the same family are dispersed, indicating dissimilarity.

**Figure 2.** Principal component analysis of the variables measured. The gray arrows represent the variables studied. The colored dots are the position of each stated species on the axes. The colors represent the families to which each species belongs.

**Figure 3.**
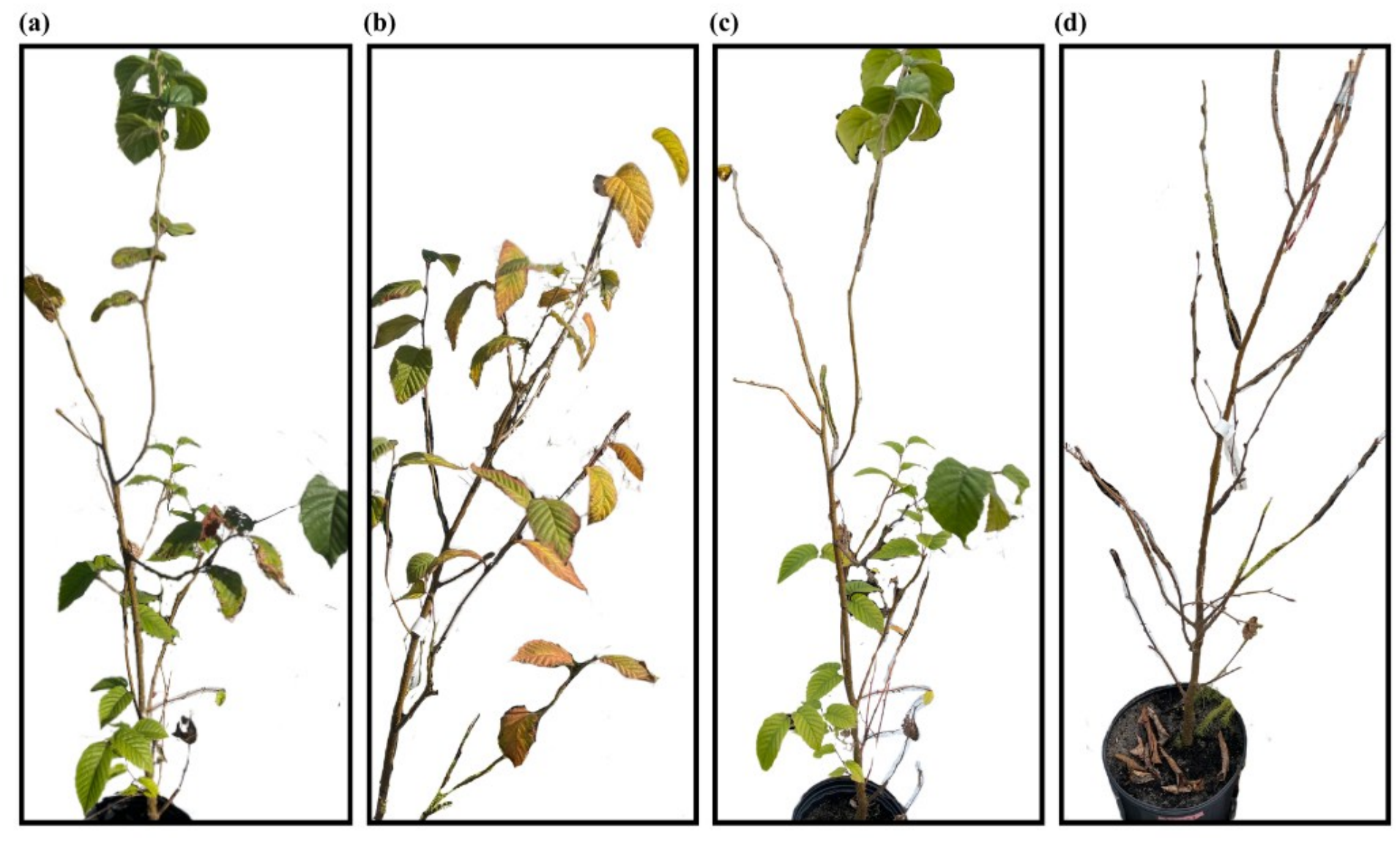
Early senescence of *Betula alleghaniensis*. (a) control plant on September 17, 2024. (b) treated plant on September 17, 2024. (c) control plant on October 10, 2024. (d) treated plant on October 10, 2024.

**Figure 5.**
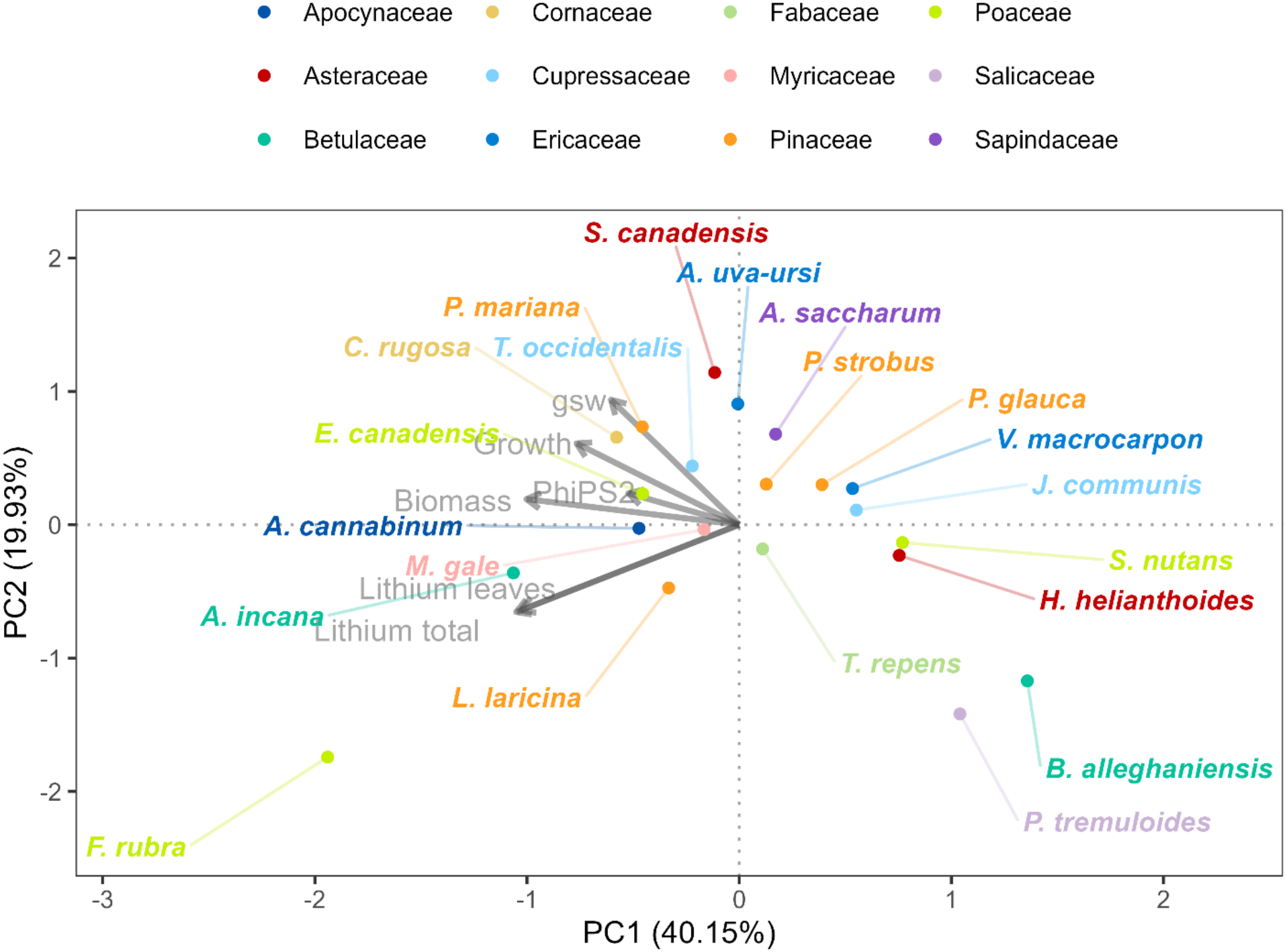
Principal component analysis of the variables measured. The gray arrows represent the variables studied. The colored dots are the position of each stated species on the axes. The colors represent the families to which each species belongs.

Following these results, we constructed a series of generalized linear models to integrate the effects of soil lithium exposure on plant growth, plant biomass, and leaf lithium accumulation, and to test for a potential phylogenetic signal in these responses. These models confirmed that species increased their leaf lithium concentration following treatment; however, neither soil lithium treatment nor leaf lithium accumulation had a significant effect on mean plant growth or mean plant biomass (Table 1). We did observe substantial heterogeneity in response variables among species, but the estimated phylogenetic component of these species-specific responses was negligible in both cases; that is, models incorporating the phylogenetic covariance matrix were not significantly better than equivalent models without this matrix. Consistently, tests for phylogenetic signals yielded non-significant values for both Blomberg’s K and Pagel’s λ (Table 1), indicating a lack of detectable phylogenetic structure in these traits.

**Table 1.** Summary of non-phylogenetic and phylogenetically informed models assessing the effects of soil lithium (Soil Li) and lithium accumulation on leaves (Li Leaves) on mean plant growth and mean plant biomass and phylogenetic signal of these traits (note that none of these signals is significant)

| Response trait / Model | *β* Soil Li | *β* Li Leaves | Blomberg’s *K* | Pagel’s *λ* |
|---|---|---|---|---|
| Li leaves |  |  | 0.532<sup>ns</sup> | 8.5 × 10<sup>-3 ns</sup> |
| Soil Li \| species | 3.394*** | --- |  |  |
| Soil Li \| species \| phylogeny | 3.412*** | --- |  |  |
| Mean plant growth |  |  | 0.149<sup>ns</sup> | 7.7 × 10<sup>-5 ns</sup> |
| Soil Li \| species | -0.058 | --- |  |  |
| Soil Li \| species \| phylogeny | -0.062 | --- |  |  |
| Li leaves\| species \| | --- | 0.217 |  |  |
| Li leaves \| species \| phylogeny | --- | 0.417 |  |  |
| Soil Li + Li leaves\| species \| | -1.433 | 0.441 |  |  |
| Soil Li + Li leaves \|species \| phylogeny | -1.387 | 0.387 |  |  |
| Mean plant mass |  |  | 0.083<sup>ns</sup> | 6.8 × 10<sup>-5 ns</sup> |
| Soil Li \| species | -2.802 | --- |  |  |
| Soil Li \| species \| phylogeny | -2.941 | --- |  |  |
| Li leaves\| species \| | --- | -0.612 |  |  |
| Li leaves \| species \| phylogeny | --- | -0.646 |  |  |
| Soil Li + Li leaves\| species \| | -3.138 | -0.156 |  |  |
| Soil Li + Li leaves \|species \| phylogeny | -3.156 | -0.151 |  |  |

## Discussion

This study aimed to determine the effects of the exposure to lithium concentration found in Li-mining contaminated soils on plants from Quebec’s flora. At the morphological level, we examined whether lithium in the soil reduces growth and biomass. At the ecophysiological level, we assessed whether lithium in the soil reduces photosynthetic capacity and whether some species have a greater capacity for lithium accumulation. At both levels, we identified the most and least sensitive species and asked whether there was a phylogenetic component to the lithium exposure response.

We expected a common negative reaction to lithium contamination among the species studied. Instead, we observed a range of responses, from hindered growth and photosynthesis to stimulated growth. Lithium accumulation also varied considerably between species. We questioned if species from the same phylogenetic families would react similarly to lithium contamination. Both the principal component analysis and the phylogenetic generalized linear mixed models revealed no trend in species response to lithium treatment, apart from a noticeable sensitivity for *B. alleghaniensis* and *P. tremuloides* and a higher capacity for lithium accumulation in *F. rubra*. Interestingly, all deciduous species, regardless of their reaction to lithium, showed signs of advanced senescence between mid-September and mid-October.

We initially hypothesized that lithium treatments would similarly affect species from the same families. Bertrand (1959) studie the environmental lithium content of species from 79 families. He found uniform lithium content in family groups indicative of a shared physiologic response to the metal. However, we found no influence of phylogenetic relatedness on lithium response in the species studied. For growth, we expected that *E. canadensis*, *F. rubra*, and *S. nutans* from the Poaceae family would show the greatest decrease, since the growth of other species from the same family, such as *Z. mays* and *Hordeum vulgare,* has been shown to be significantly reduced in soils with high lithium concentrations (Bingham, Bradford, and Page, 1964; Wallace, 1979; Hawrylak-Nowak, Kalinowska, and Szymańska, 2012). However, only *S. nutans* showed a significant decrease in growth, but other species from other families were more affected by the lithium treatment than *S. nutans*. Surprisingly, *E. canadensis* showed a significant increase in growth rather than a decrease, already suggesting a species-specific response to lithium rather than a phylogenetically conserved pattern.

We also measured dry biomass differences to provide a clearer understanding of lithium’s influence on plant growth. Studies have found that soil lithium contamination (6 mg/kg to 500 mg/kg) reduces the biomass of various species ([30-500 mg LiCl/kg] Voelcker, 1912; [6-70 mg Li^2^SO^4^/kg] Bingham, Bradford, and Page, 1964; [25-50 mg LiCl/kg] Wallace *et al*., 1977). We expected similar results given our total treatment of 185 mg LiCL/kg lithium administered in doses of 200 mg LiCL/L. As with growth, *E. canadensis* showed a significant increase in dry biomass rather than a decrease. These results indicate that species of the Poaceae family are not all vulnerable to lithium. Furthermore, the three Poaceae species did not accumulate the same amount of lithium. Based on our estimation of total lithium content, *F. rubra* accumulated ten times more lithium than *E. canadensis* and *S. nutans*. This suggests that even if species appear to respond similarly for specific variables, their overall tolerance may differ greatly. Species-specific hormetic thresholds have notably been documented for cadmium (Calabrese and Agathokleous, 2021).

The increase in plant height growth observed in certain species suggests that lithium in the soil may have a beneficial effect on growth. Growth stimulation has been reported in various species when treated with low doses of lithium (Brenchley, 1932; Hawrylak-Nowak, Kalinowska, and Szymańska, 2012). However, at high concentrations, several studies have reported a reduction in growth, as noted by Kastori, Maksimovic, and Putnikdelić (2022). These observations point to lithium induced hormetic responses in plants. Hormetic responses or hormesis are a biphasic dose response to a toxic substance where low concentrations induce a positive response and high concentrations induce a negative response (Calabrese, 2014; Shahid *et al*., 2019). When examining the percentages of differences in plant height growth, we found that species with both low and high lithium accumulation showed hormetic responses. *P. glauca* exhibited the highest increase in plant height growth, with a low accumulation in leaves and an average estimated total lithium content compared to the other species studied. Interestingly, *A. incana* showed the second-highest increase in plant height growth, with a high accumulation in leaves and high estimated total lithium content compared to the other species. However, when considering both plant height and biomass stimulation, only A. uva-ursi with low estimated total lithium content exhibited significant increases in both. Still, four other species with varying amounts of accumulated lithium showed small to large increases in plant height and biomass, suggesting similar species-specific hormetic thresholds as observed for cadmium (Calabrese and Agathokleous, 2021). The increase in plant height in species with high lithium accumulation may be a stress response rather than a positive stimulation, as there is no significant increase in biomass. This could suggest that plants are using two different strategies to face lithium exposure: lithium avoidance (i.e. *P. glauca*) and lithium accumulation/sequestration in specialized tissues or intracellular organelles (i.e. *A. incana*).

For photosynthetic capacity, we hypothesized that *H. helianthoides* and *S. canadensis* from the Asteraceae family would be less negatively affected, since lithium tolerance regarding photosynthesis has been observed in the Asteraceae species *Helianthus annuus* (Hawrylak-Nowak, Kalinowska, and Szymańska, 2012). We found no notable differences between lithium treated plants and controls in *H. helianthoides* and S*. canadensis*. We could argue that the Asteraceae species’ photosynthetic capacity was less negatively impacted by the lithium treatment, denoting a certain tolerance. However, most species studied showed reductions in both gsw and PhiPS2 smaller than *H. helianthoides*. Our results indicate that species from the same family can have different tolerances to lithium contamination. *H. helianthoides* showed a considerably greater reduction in photosynthetic capacity compared to *S. canadensis*. Both species have a low estimated total lithium content compared to the other species, but *S. canadensis* accumulated only half the amount accumulated by *H. helianthoides*. It is possible that differing capacities to accumulate lithium might influence species’ responses to lithium contamination, with species that accumulate more lithium being more negatively affected. However, of the four species with the greatest decrease in overall photosynthetic capacity, *B. alleghaniensis*, *H. helianthoides*, *M. gale*, and *P. tremuloides*, none accumulated high amounts of lithium. Lithium tolerance in plants for the photosynthetic process must be influenced by multiple factors. Still, lithium appears to have an overall negative impact on plants, even though one of the species studied, *Cornus rugosa*, showed an increase in photosynthetic capacity when grown in lithium-contaminated soil.

For lithium accumulation, we hypothesized that *Apocynum cannabinum* would accumulate the highest amount of lithium and have a high tolerance, given that a congeneric species (*A. Venetum*) can accumulate up to 1800 mg/kg in its leaves and exhibit no visible signs of toxicity (Jiang *et al*., 2014). *A. cannabinum* had the fourth-highest lithium accumulation in leaves, with 434 mg/kg, and did exhibit tolerance to lithium, showing no significant differences between control and treated plants for all variables studied. *F. rubra* had the highest lithium accumulation in leaves, with 806 mg/kg, and the highest estimated total lithium content. Lithium accumulation appears to be limited in all plants, with estimated total lithium contents ranging from 0.002% to 0.086% of the available lithium in the soil. In natural soil, lithium content averages 1.33 mg/kg in dicotyledons and 0.85 mg/kg in monocotyledons (Bertrand, 1959). In soils of high lithium content, plants have been found to accumulate between 300 -1000 mg/kg Li ([700-1500 mg/kg Li soil] Cannon, Harms, and Hamilton, 1975) *F. rubra* and *A. incana* have the highest accumulation capacities, ranking first and second, respectively, for both the lithium concentration in leaves and the estimated total lithium content. We found no significant differences between control and treated plants for these species, apart from increased growth in *A. incana*. Species with high accumulation capacity seem to be highly tolerant to lithium effects, although our linear model did not show a significant contribution of lithium accumulation to plant growth or biomass, even after controlling for phylogenetic relatedness. For instance, the five species with the highest concentrations of lithium in leaves were not more related to each other than species that were not accumulating lithium. This again points out that some plants have a high capacity for lithium accumulation or storage. Halophytes, for instance, can accumulate and transfer lithium, likely through the same process used for sodium (Na^+^) accumulation (Nkrumah and van der Ent, 2023). The wide taxonomic distribution of salt tolerance (Flowers and Colmer 2008) may thus be mirrored in the diversity of strategies used to cope with lithium exposure, as evidenced by our results.

We expected *B. alleghaniensis* and *P. tremuloides* to accumulate high amounts of lithium due to their overall vulnerability to the treatment. Surprisingly, *B. alleghaniensis* showed a low concentration in leaves and a low estimated total content, while *P. tremuloides* showed an average concentration in leaves and a low estimated total content compared to the other species. The differences in toxicity thresholds could be attributed to the different ionic requirements for each species. Some studies show a decrease in the concentrations of calcium (Ca^+2^), magnesium (Mg^+2^), potassium (K^+^), and phosphorus (P) in the tissues of plants treated with lithium (Wallace, 1979; Bakhat *et al*., 2020; Shakoor *et al*., 2023b). Plants may experience ion deficiency due to competition between lithium, a non-essential element, and essential elements needed for tissue development. This deficiency could be even more pronounced in species that require a nutrient-rich substrate.

Studies suggest that lithium accumulates in older leaves (Kastori, Maksimovic, and Putnikdelić, 2022). Lithium added to soil as an aqueous solution is easily absorbed by the plants’ ion transport mechanisms. Once in plant tissues, Li^+^ is transferred from the roots to the leaves by the phloem and then becomes immobile (Shahzad *et al*., 20216). Consequently, over time, older leaves accumulate a significant amount of lithium. We observed precocious senescence, starting at the apical bud, in all angiosperms studied, and regardless of their apparent tolerance to lithium toxicity. We first noted signs of senescence in vulnerable species, notably *B. alleghaniensis* and *P. tremuloides*. By mid-September, treated plants were already showing signs of senescence, such as yellowing leaves and drying leaf blades; signs started appearing in control plants only in October. By mid-October, all treated deciduous species showed advanced senescence, like usually shown by plants in November. Lithium therefore appears to accelerate the senescence process. Some studies have noted a reduction in photosynthetic pigments in the leaves of lithium-treated plants (Li *et al*., 2009; Hawrylak-Nowak, Kalinowska, and Szymańska, 2012). This reduction could be attributed to stimulation of enzymatic activity by Li^+^ ions present in the tissues. Hawrylak-Nowak, Kalinowska, and Szymańska (2012) noted an increase in lipid peroxidation of cell membranes in *H. annuus* and *Z. mays*. Lipid peroxidation is caused by the binding of singlet oxygen to fatty acids in the cell membrane (Cillard and Cillard, 2006). When present in plant tissues, lithium may induce the formation of reactive oxygen species (ROS), which triggers antioxidant production, pigment accumulation and leaf senescence. Bakhat et al. (2019) observed increased activity of the antioxidant enzymes SOD, CAT, and APX in *Spinacia oleracea* when treated with lithium. Some species may therefore have greater tolerance to lithium toxicity through the regulation of antioxidants in their tissues. The effect of lithium on senescence may be direct, through the catalysis of essential enzymes, or indirect, through increased cell membrane permeability.

### Perspectives for Future Studies

Our results demonstrate that lithium accumulation in plants is species-specific, suggesting that genetic factors influence lithium uptake, translocation, and accumulation. Further studies are needed to elucidate the underlying molecular mechanisms at both cellular and whole-plant levels. Given that some species accumulate lithium in their aboveground tissues, comprehensive field surveys around lithium extraction sites are also warranted to assess its environmental distribution and potential for trophic transfer. Such investigations should encompass surface and groundwater, soil and vegetation, and organisms across multiple trophic levels, including animals, to better understand lithium bioavailability, ecological exposure, and the potential for bioaccumulation in terrestrial and aquatic food webs.

## Conclusion

This study had the broad objective of highlighting the effects of lithium on a variety of species from Quebec’s flora. Morphologically, the treatment induced species-specific hormetic responses for growth and biomass. Physiologically, the treatment caused a reduction in photosynthetic capacity in most of the species studied. *B. alleghaniensis* and *P. tremuloides* responded negatively to all variables studied with low lithium accumulation. *F. rubra* and *A. incana* displayed the highest capacity for lithium accumulation between the studied species and zero to small negative effects. Interestingly, we observed precocious senescence in treated plants, which could be explained directly or indirectly by lithium in the soil. Our results highlight the importance of studying a range of species beyond the agri-food industry and integrate results into models that control for phylogenetic relatedness. The accumulation of lithium in soils is a current issue that must be addressed from an environmental perspective, as accelerated senescence could disrupt ecosystems over time.

## Acknowledgements

The authors acknowledge the use of AI for translating the text from French to English (DeepL) and improving readability (InstaText).

## Data availability statement

Data is available upon request.

