## Supplemental Material for "Evidence of early senescence in Quebec native plants treated with high doses of lithium"

Table S1. Species studied

| Family | Species | Common name | Type |
| --- | --- | --- | --- |
| Apocynaceae | *Apocynum cannabinum* | Canada hemp | Herbaceous perennial |
| Betulaceae | *Alnus incana* | Speckled alder | Deciduous broadleaf tree |
| Sapindaceae | *Acer saccharum* | Sugar maple | Deciduous broadleaf tree |
| Ericaceae | *Arctostaphylos uva-ursi* | Common bearberry | Broadleaf evergreen shrub |
| Betulaceae | *Betula alleghaniensis* | Yellow birch | Deciduous broadleaf tree |
| Cornaceae | *Cornus rugosa* | Roundleaf dogwood | Deciduous broadleaf shrub |
| Poaceae | *Elymus canadensis* | Canada wild rye | Herbaceous perennial |
| Poaceae | *Festuca rubra* | Red fescue | Herbaceous perennial |
| Asteraceae | *Heliopsis helianthoides* | Oxeye sunflower | Herbaceous perennial |
| Cupressaceae | *Juniperus communis* | Common juniper | Needled evergreen shrub |
| Pinaceae | *Larix laricina* | Tamarack | Deciduous needled tree |
| Myricaceae | *Myrica gale* | Sweetgale | Deciduous shrub |
| Pinaceae | *Picea glauca* | White spruce | Needled evergreen tree |
| Pinaceae | *Picea mariana* | Black spruce | Needled evergreen tree |
| Pinaceae | *Pinus strobus* | Eastern white pine | Needled evergreen tree |
| Salicaceae | *Populus tremuloides* | American aspen | Deciduous tree |
| Asteraceae | *Solidago canadensis* | Canadian goldenrod | Herbaceous perennial |
| Poaceae | *Sorghastrum nutans* | Indian grass | Herbaceous perennial |
| Cupressaceae | *Thuja occidentalis* | Eastern white-cedar | Needled evergreen tree |
| Fabaceae | *Trifolium repens* | White clover | Herbaceous perennial |
| Ericaceae | *Vaccinium macrocarpon* | American cranberry | Broadleaf evergreen shrub |

Table S2. Statistical analysis results for each variable and species studied.

| Species | Difference of means ($\mu_1 - \mu_2$) | Percentage change (%) | p-value (p) | 95% Confidence interval | Statistical test |
| --- | --- | --- | --- | --- | --- |
| **Plant Height (cm)** | | | | | |
| *Apocynum cannabinum* | 1.815 | 30.97 | 0.612 | [-7.514, 3.863] | Student’s permutation |
| *Alnus incana* | 2.134 | 306.83 | $< 0.001$ | [-3.457, -0.775] | Student’s permutation |
| *Acer saccharum* | -0.187 | 45.82 | 0.383 | [-0.208, 0.589] | Student’s permutation |
| *Arctostaphylos uva-ursi* | 1.446 | 100.14 | 0.041 | [-2.862, -0.086] | Student’s permutation |
| *Betula alleghaniensis* | -0.948 | 39.06 | 0.144 | [-0.314, 2.212] | Student’s permutation |
| *Cornus rugosa* | 1.569 | 100.95 | 0.093 | [-3.354, 0.294] | Student’s permutation |
| *Elymus canadensis* | 2.178 | 177.11 | 0.071 | [-3.670, $6.708e^{-5}$] | Wilcoxon-Mann-Whitney |
| *Festuca rubra* | 0.0285 | 1.85 | 0.969 | [-1.368, 1.263] | Student’s permutation |
| *Heliopsis helianthoides* | -3.499 | 26.34 | 0.243 | [-2.254, 9.328] | Student’s permutation |
| *Juniperus communis* | -1.298 | 13.67 | 0.557 | [-2.948, 5.564] | Student’s permutation |
| *Larix laricina* | -0.4335 | 25.28 | 0.288 | [-0.346, 1.223] | Student’s permutation |
| *Myrica gale* | 1.913 | 66.68 | 0.301 | [-5.508, 1.628] | Student’s permutation |
| *Picea glauca* | 1.152 | 693.67 | $< 0.001$ | [-1.930, $-6.255e^{-6}$] | Wilcoxon-Mann-Whitney |
| *Picea mariana* | 4.828 | 256.99 | 0.055 | [-9.813, -0.003] | Student’s permutation |
| *Pinus strobus* | -0.191 | 42.35 | 0.198 | [-0.097, 0.488] | Student’s permutation |
| *Populus tremuloides* | -8.708 | 77.75 | 0.001 | [1.920, 8.310] | Wilcoxon-Mann-Whitney |
| *Solidago canadensis* | -1.774 | -30.06 | 0.129 | [-0.432, 4.113] | Student’s permutation |
| *Sorghastrum nutans* | -4.253 | 61.66 | 0.073 | [-0.366, 8.841] | Student’s permutation |
| *Thuja occidentalis* | -0.152 | 3.92 | 0.918 | [-2.379, 2.734] | Student’s permutation |
| *Trifolium repens* | -1.993 | 70.00 | $< 0.001$ | [0.860, 3.290] | Wilcoxon-Mann-Whitney |
| *Vaccinium macrocarpon* | 0.486 | 3.38 | 0.870 | [-6.178, 5.218] | Student’s permutation |
| **Wet biomass (g)** | | | | | |
| *Apocynum cannabinum* | -25.342 | 12.66 | 0.719 | [-105.182, 155.746] | Student’s permutation |
| *Alnus incana* | 2.347 | 1.08 | 0.950 | [-88.447, 83.753] | Student’s t-test |
| *Acer saccharum* | -31.187 | 24.08 | 0.045 | [0.928, 61.446] | Student’s t-test |
| *Arctostaphylos uva-ursi* | 25.102 | 80.48 | 0.022 | [-45.494, -4.710] | Student’s t-test |
| *Betula alleghaniensis* | -69.052 | 27.34 | 0.078 | [-9.799, 147.903] | Student’s t-test |
| *Cornus rugosa* | -4.774 | 1.49 | 0.915 | [-95.623, 105.171] | Student’s t-test |
| *Elymus canadensis* | 28.157 | 52.67 | 0.043 | [-56.314, 0.000] | Student’s permutation |
| *Festuca rubra* | 45.931 | 13.12 | 0.483 | [-189.765, 97.903] | Student’s t-test |
| *Heliopsis helianthoides* | -57.089 | 24.92 | 0.177 | [-31.857, 146.034] | Student’s t-test |
| *Juniperus communis* | -40.779 | 6.05 | 0.772 | [-273.443, 355.001] | Student’s t-test |
| *Larix laricina* | -16.747 | 8.47 | 0.550 | [-45.064, 78.558] | Student’s t-test |

| | | | | | |
|---|---|---|---|---|---|
| *Myrica gale* | 14.215 | 11.26 | 0.753 | [-102.831, 74.401] | Student’s permutation |
| *Picea glauca* | -49.220 | 11.71 | 0.626 | [-68.233, 166.673] | Student’s permutation |
| *Picea mariana* | 76.681 | 19.82 | 0.380 | [-267.069, 113.706] | Student’s t-test |
| *Pinus strobus* | -7.322 | 22.37 | 0.204 | [-4.875, 19.520] | Student’s t-test |
| *Populus tremuloides* | -46.686 | 21.92 | 0.133 | [-17.713, 111.084] | Student’s t-test |
| *Solidago canadensis* | -15.340 | 23.62 | 0.460 | [-31.047, 61.726] | Student’s t-test |
| *Sorghastrum nutans* | 67.236 | 27.43 | 0.740 | [-87.171, 221.644] | Student’s permutation |
| *Thuja occidentalis* | 39.688 | 9.34 | 0.285 | [-119.469, 40.094] | Student’s t-test |
| *Vaccinium macrocarpon* | -75.163 | 45.76 | 0.1682 | [-40.492, 190.817] | Student’s t-test |
| **Dry biomass (g)** | | | | | |
| *Apocynum cannabinum* | -9.622 | 15.22 | 0.680 | [-34.780, 52.852] | Student’s permutation |
| *Alnus incana* | -5.077 | 5.22 | 0.813 | [-21.670, 30.580] | Student’s permutation |
| *Acer saccharum* | -15.716 | 26.71 | 0.038 | [1.083, 30.349] | Student’s t-test |
| *Arctostaphylos uva-ursi* | 8.756 | 70.92 | 0.047 | [-17.352, -0.160] | Student’s t-test |
| *Betula alleghaniensis* | -32.614 | 23.41 | 0.119 | [-10.521, 75.749] | Student’s t-test |
| *Cornus rugosa* | -13.578 | 6.03 | 0.681 | [-59.815, 86.971] | Student’s t-test |
| *Elymus canadensis* | 7.922 | 56.73 | 0.050 | [-15.844, 0.124] | Student’s permutation |
| *Festuca rubra* | 19.318 | 20.55 | 0.398 | [-69.178, 30.542] | Student’s t-test |
| *Heliopsis helianthoides* | -20.204 | 32.19 | 0.067 | [-1.780, 42.188] | Student’s t-test |
| *Juniperus communis* | -25.276 | 5.61 | 0.807 | [-205.793, 256.345] | Student’s t-test |
| *Larix laricina* | -9.256 | 12.53 | 0.304 | [-10.159, 28.671] | Student’s t-test |
| *Myrica gale* | 2.060 | 3.86 | 0.918 | [-46.631, 42.512] | Student’s t-test |
| *Picea glauca* | -26.884 | 16.09 | 0.672 | [-33.604, 87.372] | Student’s permutation |
| *Picea mariana* | 9.508 | 4.76 | 0.651 | [-56.140, 37.124] | Student’s t-test |
| *Pinus strobus* | -2.454 | 27.78 | 0.115 | [-0.456, 5.364] | Student’s permutation |
| *Populus tremuloides* | -22.262 | 28.41 | 0.092 | [-4.526, 49.050] | Student’s t-test |
| *Solidago canadensis* | -4.520 | 25.67 | 0.407 | [-7.590, 16.630] | Student’s t-test |
| *Sorghastrum nutans* | -25.100 | 34.99 | 0.740 | [-29.772, 79.972] | Student’s permutation |
| *Thuja occidentalis* | 21.788 | 9.63 | 0.288 | [-65.900, 22.324] | Student’s t-test |
| *Vaccinium macrocarpon* | -30.853 | 50.54 | 0.177 | [-17.693, 79.399] | Student’s t-test |
| **Stomatal conductance (gsw)** | | | | | |
| *Apocynum cannabinum* | -0.037 | 17.26 | 0.397 | [-0.047, 0.121] | Student’s permutation |
| *Alnus incana* | -0.012 | 8.25 | 0.623 | [-0.034, 0.056] | Student’s permutation |
| *Acer saccharum* | 0.015 | 18.65 | 0.592 | [-0.068, 0.038] | Student’s permutation |
| *Arctostaphylos uva-ursi* | 0.017 | 7.59 | 0.813 | [-0.137, 0.103] | Student’s permutation |
| *Betula alleghaniensis* | -0.131 | 45.69 | 0.013 | [0.015, 0.148] | Wilcoxon-Mann-Whitney |
| *Cornus rugosa* | $< -0.001$ | 0.29 | 0.992 | [-0.067, 0.071] | Student’s permutation |
| *Heliopsis helianthoides* | -0.038 | 26.66 | 0.121 | [-0.008, 0.076] | Wilcoxon-Mann-Whitney |

| | | | | | |
|---|---|---|---|---|---|
| *Myrica gale* | -0.051 | 23.54 | 0.144 | [-0.016, n.s..118] | Student’s permutation |
| *Populus tremuloides* | -0.074 | 22.47 | 0.131 | [-0.021, 0.170] | Student’s permutation |
| *Solidago canadensis* | 0.031 | 15.64 | 0.324 | [-0.091, 0.029] | Student’s permutation |
| **Effective quantum efficiency of photosystem II (PhiPS2)** | | | | | |
| *Apocynum cannabinum* | -0.011 | 2.38 | 0.820 | [-0.083, 0.106] | Student’s permutation |
| *Alnus incana* | -0.033 | 5.84 | 0.343 | [-0.034, 0.102] | Student’s permutation |
| *Acer saccharum* | -0.067 | 14.98 | 0.110 | [-0.015, 0.147] | Student’s permutation |
| *Arctostaphylos uva-ursi* | -0.111 | 18.30 | 0.002 | [0.039, 0.185] | Student’s permutation |
| *Betula alleghaniensis* | -0.082 | 16.21 | 0.034 | [0.007, 0.159] | Student’s permutation |
| *Cornus rugosa* | 0.016 | 3.61 | 0.715 | [-0.106, 0.073] | Student’s permutation |
| *Heliopsis helianthoides* | -0.065 | 12.99 | 0.127 | [-0.018, 0.149] | Student’s permutation |
| *Myrica gale* | -0.055 | 8.59 | 0.102 | [-0.010, 0.120] | Student’s permutation |
| *Populus tremuloides* | -0.058 | 10.87 | 0.160 | [-0.023, 0.138] | Student’s permutation |
| *Solidago canadensis* | -0.012 | 2.19 | 0.747 | [-0.058, 0.082] | Student’s permutation |

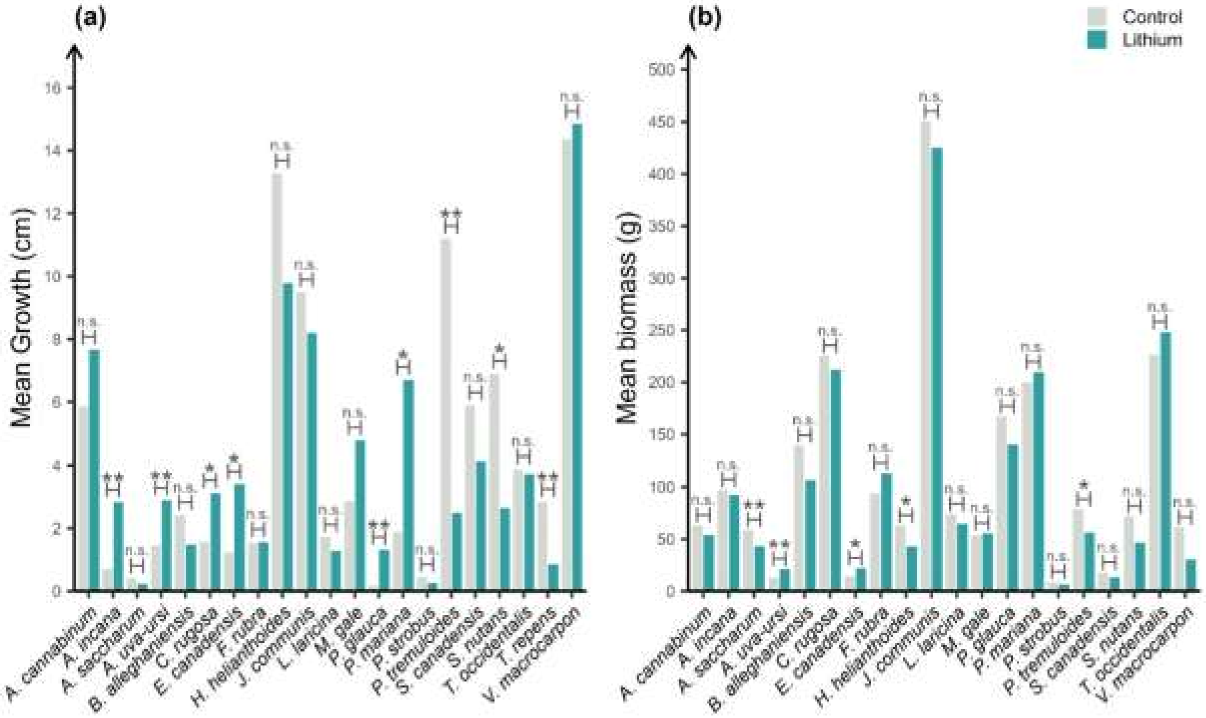


**Figure S1. Effects of lithium on mean growth (a) and mean dry biomass (b) of the species tested.** The x-axis shows species studied. The significance of the tests is indicated above each species group as follows: “n.s.” for non-significant, “*” for p-value $< \alpha = 0.10$, and “**” for p-value $< \alpha = 0.05$.

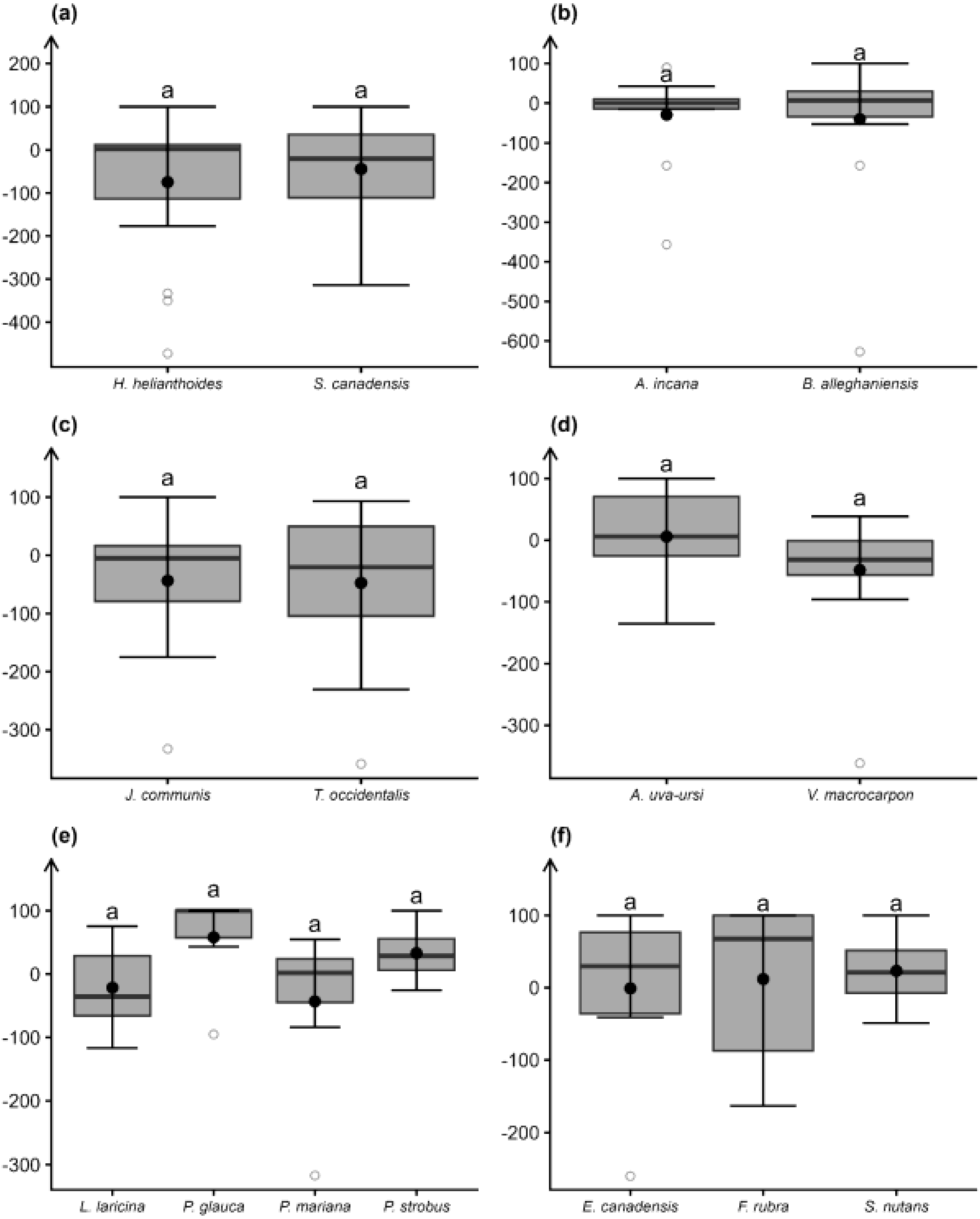


**Figure S2. ANOVA of the variation percentage in growth between controls and treated plants.** (a) Asteraceae. (b) Betulaceae. (c) Cupressaceae. (d) Ericaceae. (e) Pinaceae. (f) Poaceae. The x-axis shows the species concerned. Significant differences between species within the same family are indicated by the letters “a” and “b.”

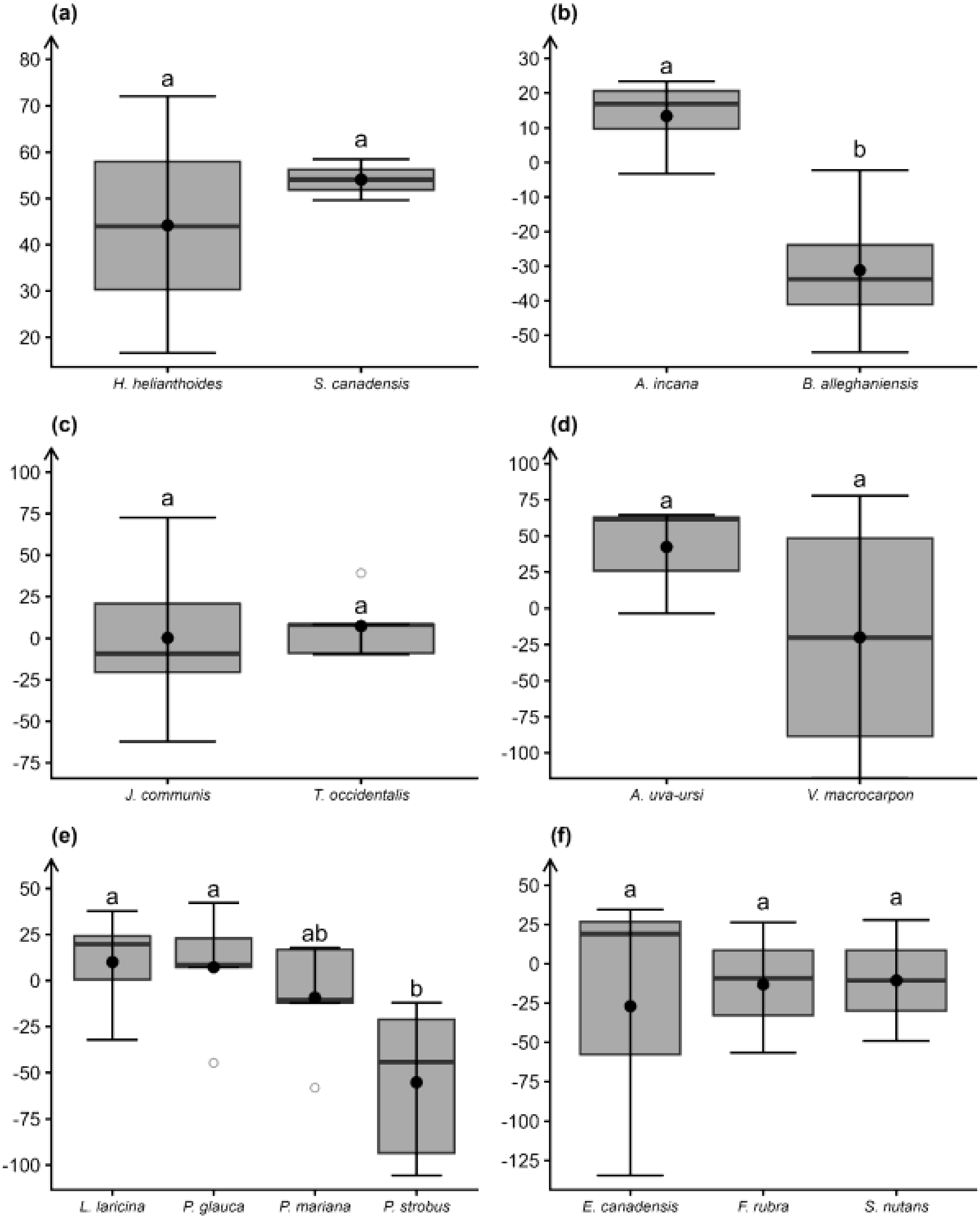


**Figure S3. ANOVA of the variation percentage in dry biomass between controls and treated plants.** (a) Asteraceae. (b) Betulaceae. (c) Cupressaceae. (d) Ericaceae. (e) Pinaceae. (f) Poaceae. The x-axis shows the species concerned. Significant differences between species within the same family are indicated by the letters “a” and “b.”

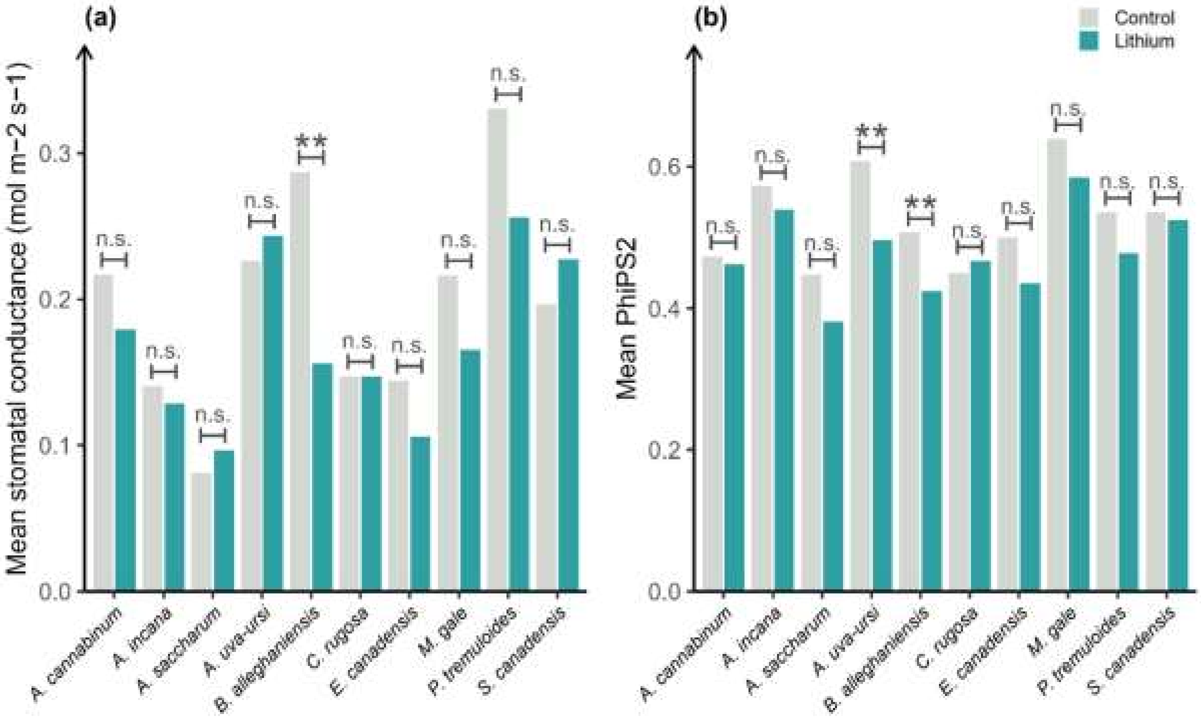


**Figure S4. Effects of lithium on mean stomatal conductance** (a) and mean **Photosystem II fluorescence rate (b) for ten of the species studied.** The x-axis shows the species studied. The significance of the tests is indicated above each species group as follows: “n.s.” for non-significant, “*” for p-value $< \alpha = 0.10$, and “**” for p-value $< \alpha = 0.05$.

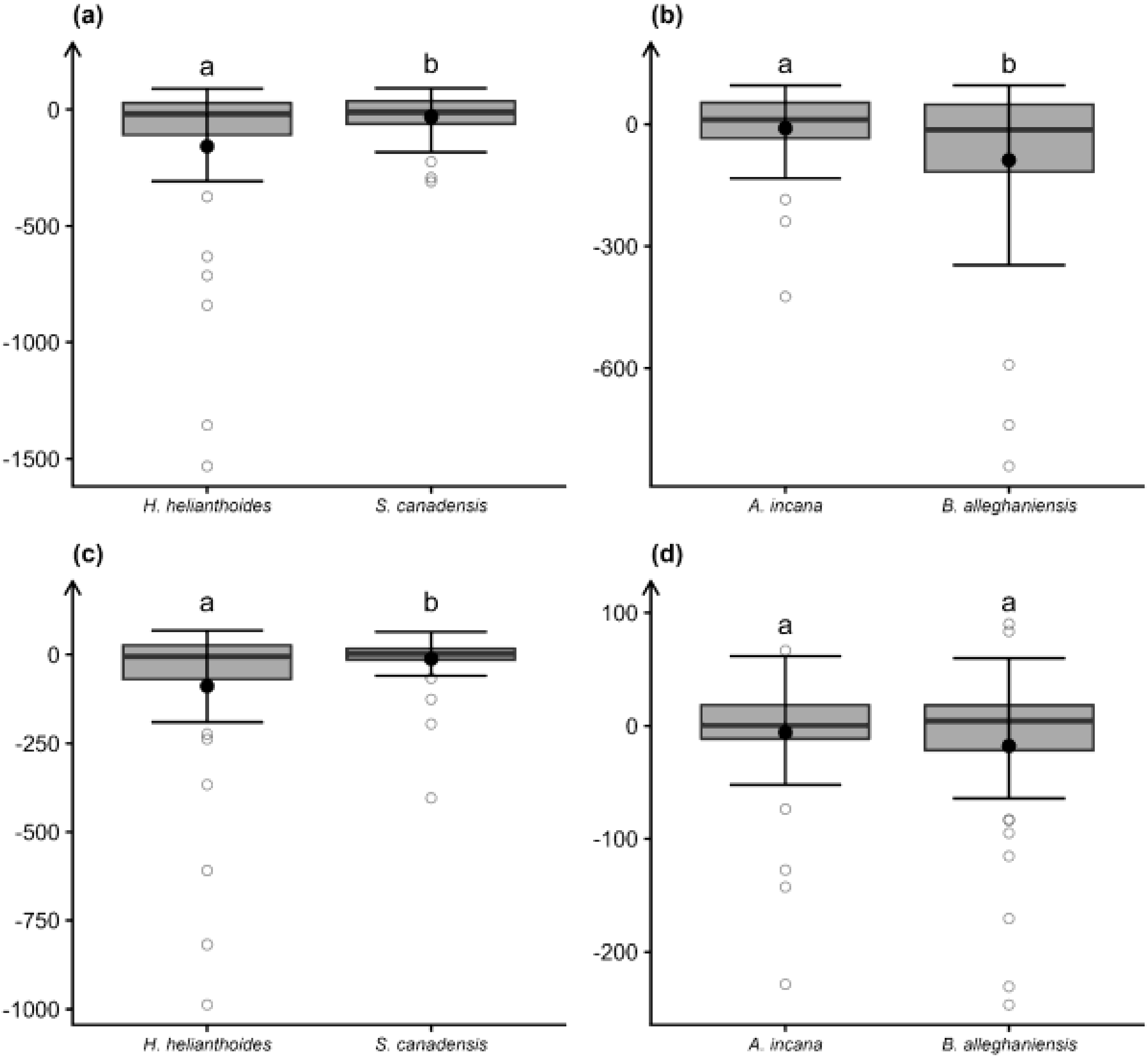


**Figure S5. ANOVA of the variation percentage in stomatal conductance and Photosystem II fluorescence rate between controls and treated plants.** (a) Asteraceae stomatal conductance. (b) Betulaceae stomatal conductance. (c) Asteraceae photosystem II fluorescence rate. (d) Betulaceae photosystem II fluorescence rate. The x-axis shows the species concerned. Significant differences between species within the same family are indicated by the letters “a” and “b.”

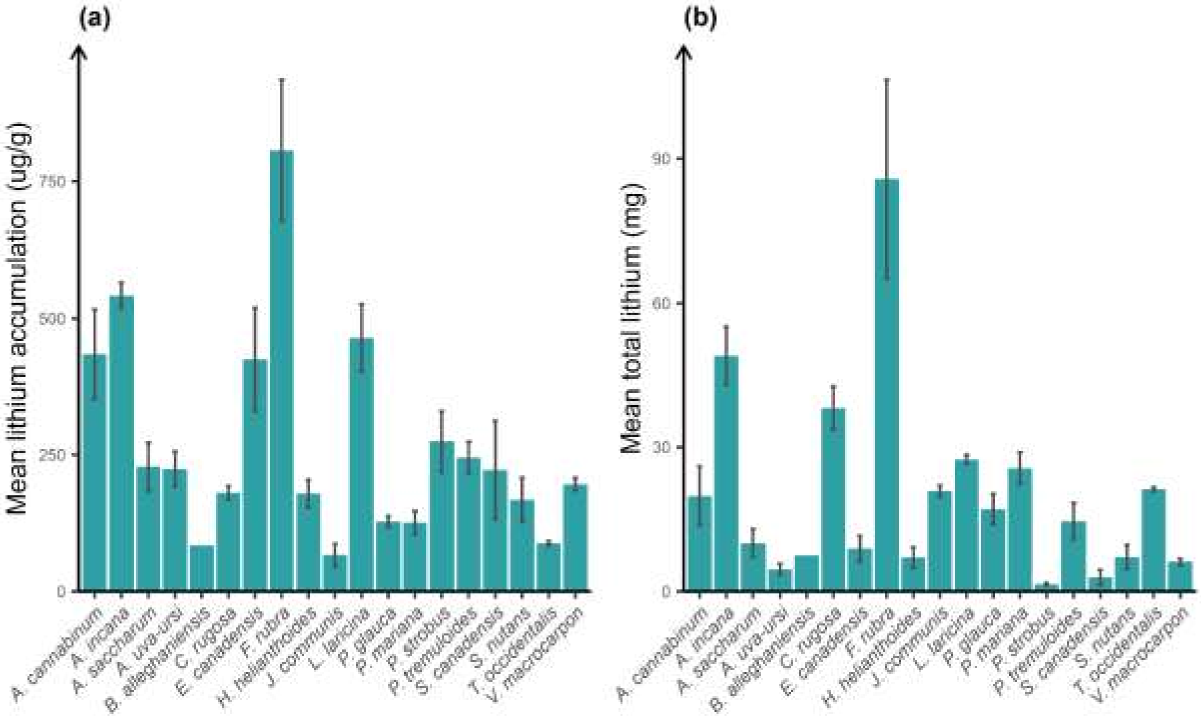


**Figure S6. Mean lithium concentration in leaves and estimated total lithium accumulation.** The x-axis the species concerned.

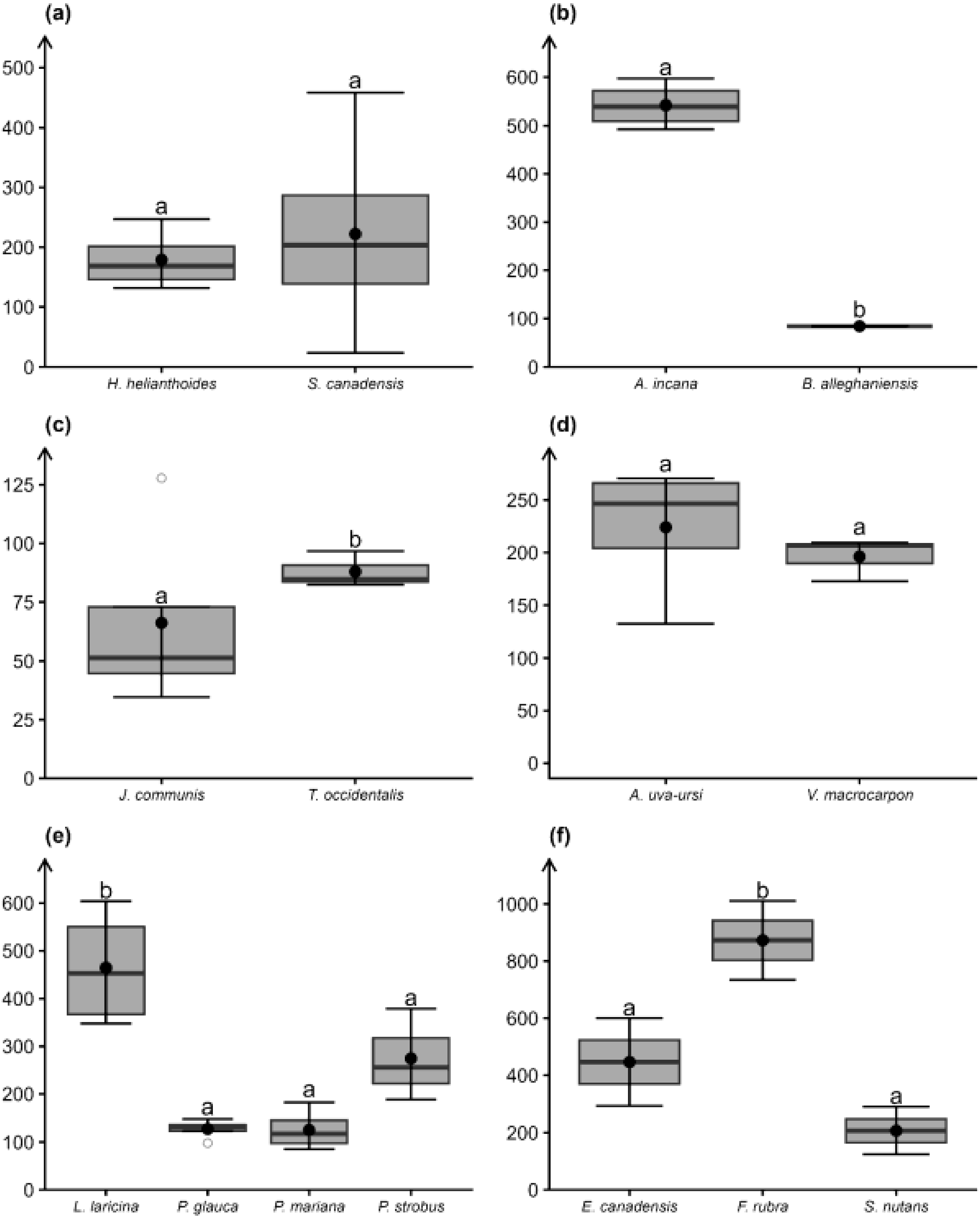


**Figure S7. ANOVA of lithium concentration in leaves between species of the same family.** (a) Asteraceae. (b) Betulaceae. (c) Cupressaceae. (d) Ericaceae. (e) Pinaceae. (f) Poaceae. The x-axis shows the species concerned. Significant differences between species within the same family are indicated by the letters “a” and “b.”

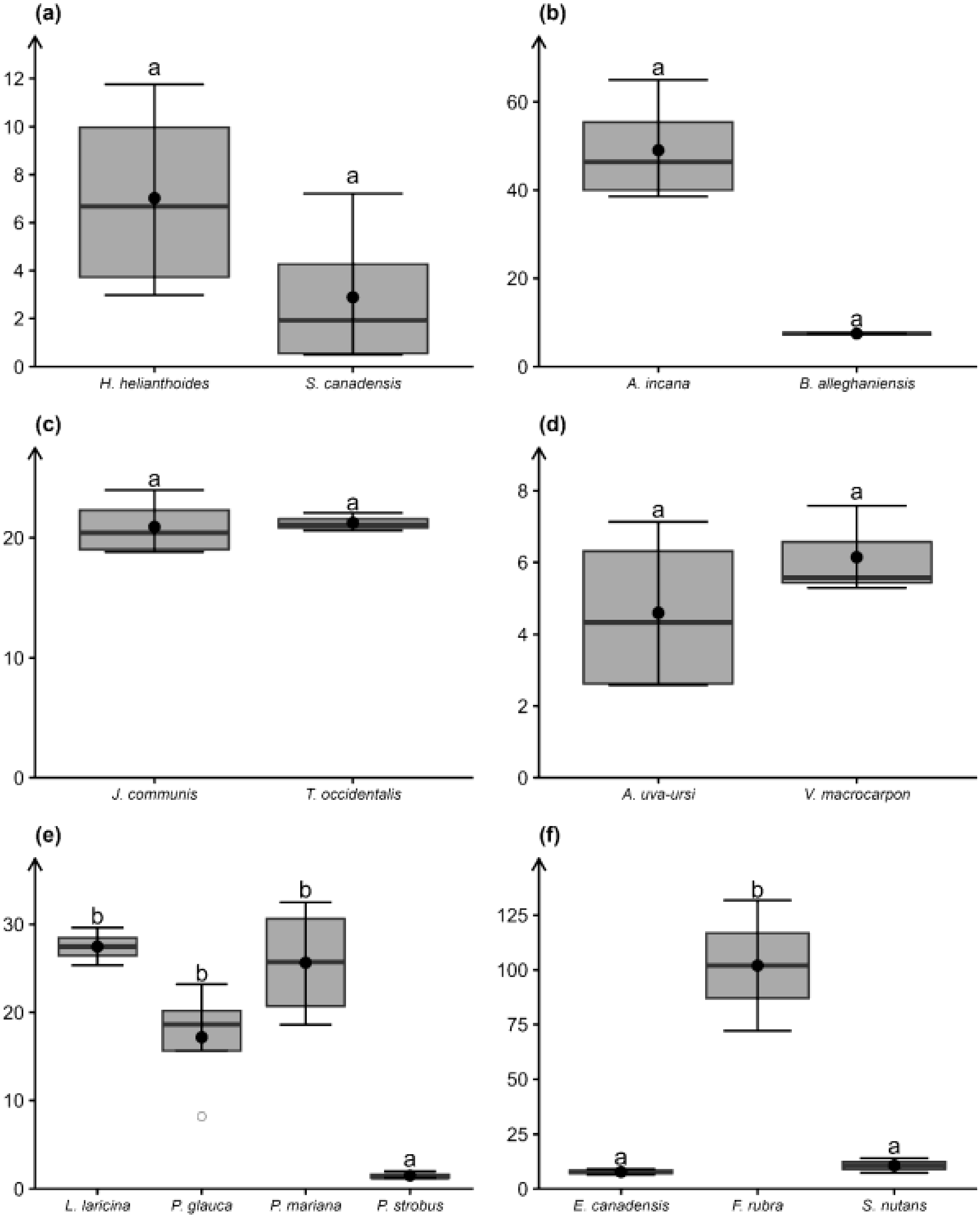


**Figure S8. ANOVA of estimated total lithium content between species of the same family.** (a) Asteraceae. (b) Betulaceae. (c) Cupressaceae. (d) Ericaceae. (e) Pinaceae. (f) Poaceae. The x-axis shows the species concerned. Significant differences between species within the same family are indicated by the letters “a” and “b.”
